# Characterization of a Minimal Structural Determinant in the Major Cross-Neutralizing Epitope of the Human Papillomavirus L2 Capsid Protein

**DOI:** 10.64898/2026.12.08.772167

**Authors:** Yueru Zhang, Johan Philip Zeelen, Monique van Straaten, Peter Sehr, Tanja Schlechter, Ilse Hofmann, Kamel El Omari, Ecem Kaplan, Caterina Canetta, Martin Müller, Erec Stebbins

## Abstract

The minor capsid protein L2 of human papillomavirus (HPV) contains promising vaccine targets in its N-terminal region. However, structural information on L2 remains limited. To address this gap, we determined the crystal structures of HPV16 and HPV18 L2 epitopes in complex with a cross-reactive, neutralizing monoclonal antibody (A16). The structures show that antigen recognition is focused on residues 20-31 of L2, a region that is highly conserved across many HPV types. In the Fab_A16 complex, this minimal L2 epitope assumes a similar conformation to those predicted for the peptide alone and the peptide fused to thioredoxin, suggesting that this fold may be an intrinsic characteristic of the L2 N-terminus. Unexpectedly, a chloride ion bridges the peptide-antibody interface, serving as a significant determinant of binding affinity. Altogether, these results provide a structural and mechanistic foundation for the design and optimization of L2-based vaccines.

## Introduction

Human papillomaviruses (HPVs) infect mucosal tissues and basal epithelial cells of human skin. They are highly transmittable, and persistent infection can lead to a range of diseases, including several malignancies, most notably cervical cancer^1,2^. Cervical cancer remains one of the most common cancers in women worldwide and continues to cause substantial mortality, mostly in low- and middle-income countries^3,4^. Although there have been important advances in prevention, HPV still creates a high global burden of disease, making affordable, effective strategies to control or eliminate infection an important priority.

HPV is a small, non-enveloped virus with an icosahedral capsid composed of the major capsid protein L1 and the minor capsid protein L2. Five L1 molecules assemble into a pentamer, and 72 such pentamers form a T=7 icosahedral shell^5,6^. The minor capsid protein L2 resides within the interior of the L1 shell and contributes to capsid stabilization^7–9^. The L2 protein performs multiple essential functions during the viral life cycle, including encapsidation of the viral genome^10^, mediation of cell entry^11,12^, penetration of the endosomal membrane^13,14^, and intracellular trafficking of the viral genome^15^.

All currently licensed HPV vaccines are based on virus-like particles formed by the HPV L1 protein, and are available in bivalent, quadrivalent or nonavalent formulations^16^. With the high efficacy of these L1-based vaccines, the prevalence of HPV infection and cervical cancer incidence in countries with high vaccination rates has been reduced significantly^17–20^. However, their high production and distribution costs limit accessibility in low- and middle-income countries, where HPV infection rates and cervical cancer incidence remain high. Statistics from the International Agency for Research on Cancer show that there were in excess of 660,000 new cases of cervical cancer worldwide in 2022, with 340,000 reported deaths. Low- and middle-income countries accounted for more than 80% of the cases and approximately 90% of deaths^21^. The development of next-generation HPV vaccines based on the HPV L2 protein could help to address these disparities. L2-based vaccine candidates have the potential to be easier and less expensive to produce, more stable during storage, and capable of providing broader cross-type protection than existing L1-based vaccines^22–25^. Building on extensive preclinical and experimental validation, a lead candidate, PANHPVAX (pfTrx-8mer-OVX313), has now entered clinical trials to further evaluate its safety and efficacy^26,27^.

However, this success has been limited to certain HPV types. As an example, the vaccination induces weaker neutralizing antibody responses against HPV31 and HPV59, even though the immunogenic peptides for these types are included in the L2 epitope string ^26^. Two explanations are possible for these failures, and they are not mutually exclusive. The first hypothesizes that the relevant epitopes may be occluded in the vaccine construct and therefore not exposed sufficiently to the immune system. The second raises the possibility that the failure lies in a difference between the conformation of the epitope in the vaccine and that occurring in the viral capsid itself, making the recognition of the linear peptide irrelevant in the infection context. To examine these hypotheses, studies are required that reveal L2 structure and function at atomic resolution. It is likely that maintaining the native structural context of the immunogenic L2 epitopes is required to optimize the antibody response, and a vaccine-design strategy based on structural knowledge would enhance progress in this area^28^. Recent progress in machine-learning has dramatically altered the landscape of structural prediction and protein design, expanding the feasibility and impact of structure-guided paradigms^29^. However, the L2 immunogenic epitope is short even by the standards of these new technologies, with *in silico* prediction often performing poorly in such contexts, requiring studies going beyond pure modeling.

While there is significant structural information available for the L1 protein of HPV obtained from high-resolution crystal structures and cryo-electron microscopy, such studies are very limited for the L2 protein^30–33^. Cryo-EM reconstructions of the capsid, combined with *in silico* modeling, have provided preliminary insights into the approximate location of L2 density. However, to date, the overall structure of L2 has not been resolved^34–36^.

In this study, we focus on the structure of the N-terminal cross-neutralization epitope of HPV L2, corresponding to amino acids 20-38. We selected HPV16 and HPV18 as they are high-risk types with a strong association with cervical cancer, utilizing an HPV16-elicited monoclonal antibody known to bind L2 to form stable complexes for co-crystallization. We solved the crystal structures of both the HPV16 and the HPV18 L2 epitopes bound to this antibody. The results provide important mechanistic insights into L2 epitope conformation, its presentation, and its recognition by host antibodies. This information can be used in the rational design and optimization of next-generation vaccines based on L2.

## Results

### HPV16- and HPV18-L2-derived peptides binding to the Fab of an anti-HPV16 L2 neutralizing antibody

HPV L2 can be targeted by neutralizing antibodies binding to a cross-neutralization epitope located in the amino terminus between amino acids 20-38^27^. To deepen our knowledge of this immunogenic domain in HPV L2, we performed a structural characterization of the cross-neutralization epitope in complex with its cognate antibody. As an initial approach, we selected the HPV16 L2 aa20–38 peptide (pepL16) and the HPV18 L2 aa20–38 peptide (pepL18), with their sequences provided in Fig. 1A. Previously, hybridoma technology was employed to generate monoclonal antibodies targeting the HPV16 L2 epitope (amino acid 20-38). Among them, an antibody (K18L2_20-38_) exhibited strong reactivity toward this epitope, as demonstrated by enzyme-linked immunosorbent assay (ELISA) and pseudovirus-based neutralization assays^27^, and this antibody is hereafter termed A16. In addition, cross-reactivity was observed with the L2 peptides from other HPV types, including HPV18.

**Figure 1.**
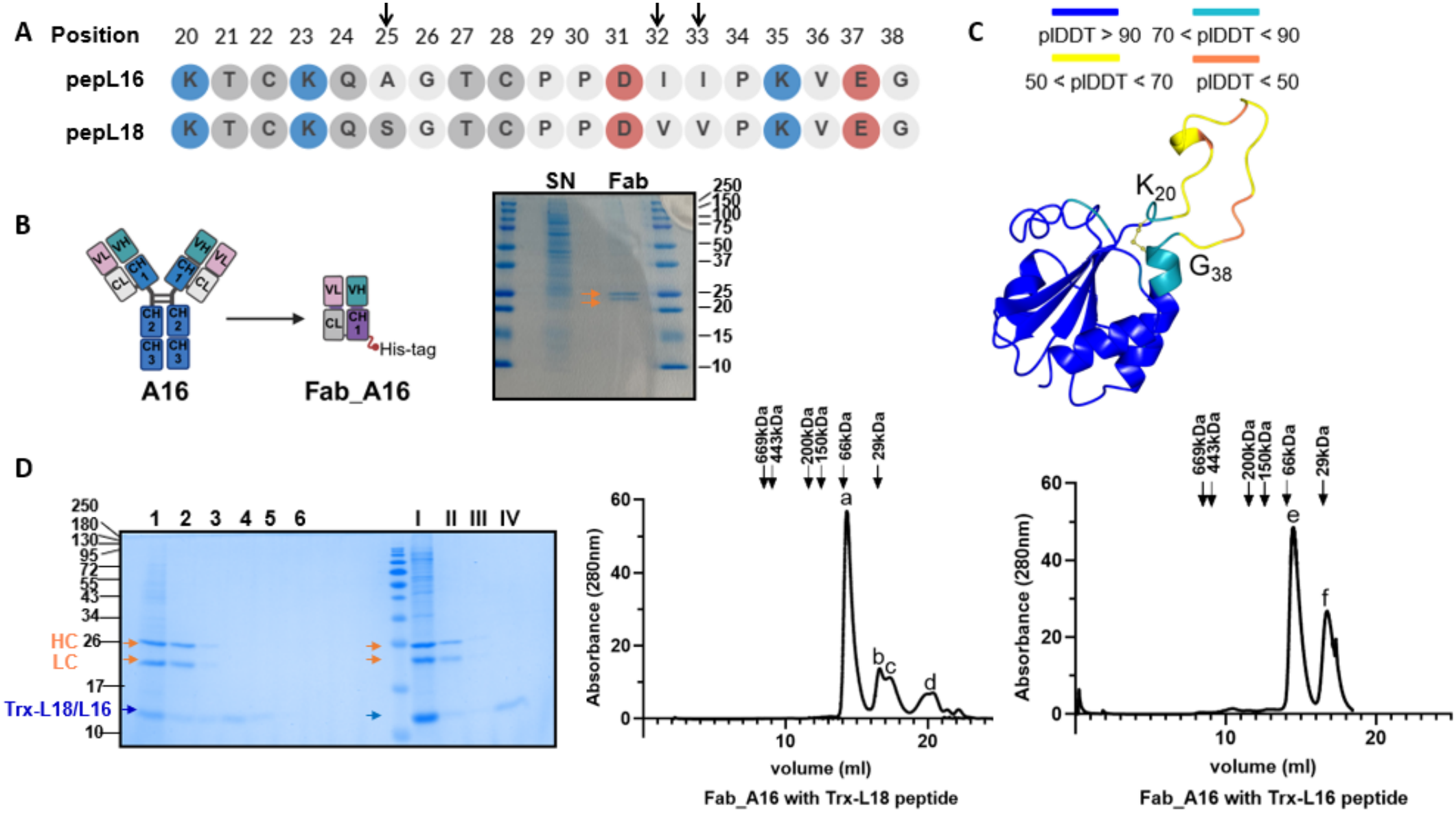
Trx-fused L2 peptides formed stable complexes with Fab_A16. **A.** Schematic representation of pepL16 and pepL18. Sequence alignment shows the high similarity between pepL16 and pepL18. Amino acid differences between the two peptides are indicated by arrows. **B.** Design and production of Fab_A16. The Fab fragment was constructed by fusing the variable regions of the heavy and light chains from antibody A16 to murine IgG2a and kappa chain constant domains, respectively. A histidine tag was added to the C-terminus of the heavy chain for purification. Fab_A16 was expressed in HEK293 cells via co-transfection of the heavy and light chain constructs. SDS-PAGE analysis shows Fab_A16 in the supernatant (SN) and after purification by nickel column. Orange arrows indicate the purified heavy and light chains (∼25kDa). **C.** AlphaFold3-predicted structure of pepL16 inserted into Trx (E.coli), illustrating that the pepL16 is presented as an exposed loop extending from the Trx scaffold. Residues are colored according to predicted local distance difference test (plDDT) scores, as indicated. The loop region exhibits low plDDT scores, suggesting low confidence in the predicted structure. The N-terminal lysine and C-terminal glycine residues of the pepL16 are labeled. **D.** Complex formation of Fab_A16 with Trx-L2 fusion proteins. Trx-L18 and Trx-L16 were incubated with Fab_A16 at molar excess and analyzed by size exclusion chromatography (SEC). For the Trx-L18 mixture, early co-elution of Fab_A16 and Trx-L18 were observed at SEC peak a (lane 2 in SDS-PAGE), indicating stable complex formation. SDS-PAGE analysis of SEC fractions shows: lane 1, input mixture prior to SEC; lane 3, fractions eluting between peak a and peak b; lane 4, fraction corresponding to peak b; lane 5, fraction to peak c; and lane 6, fraction to peak d. For the Trx-L16 mixture, Fab_A16 co-eluted with it at SEC peak e (lane II in SDS-PAGE). SDS-PAGE analysis shows: lane I, input mixture prior to SEC; lane III, fractions eluting between peak e and f; and lane IV, fraction to peak f. Orange arrows indicate the heavy (HC) and light (LC) chains of Fab_A16, the blue arrows indicate Trx-L18 in lane 1-6, or Trx-L16 in lane I-IV.

Attempts to crystallize the full-length antibody (A16) in complex with pepL16 were unsuccessful, likely due to the inherent flexibility of the intact IgG molecule. To improve the crystallization outcomes, we generated the antigen-binding fragment (Fab) by identifying the variable regions of the A16 heavy and light chains using next-generation sequencing (Materials and Methods). These sequences were then cloned into expression vectors. Recombinant Fab_A16 was expressed in HEK293 cells and subsequently purified, as shown in Fig. 1B (orange arrows).

To verify that the purified Fab_A16 retained its antigen binding activity, an ELISA was performed using pepL16 and pepL18 (Supplementary Figure 1). Fab_A16 exhibited strong binding to its primary target, the pepL16, and showed cross-reactivity with the pepL18, consistent with the intact A16 antibody. Interestingly, we found that Fab_A16 did not neutralize HPV16 pseudovirus (Supplementary Figure 2A). This may reflect the absence of the bivalent IgG architecture, which can enhance antigen binding through avidity and may be required for efficient virion neutralization. Nevertheless, to further confirm stable complex formation between Fab_A16 and the peptides, size exclusion chromatography (SEC) was conducted with pepL16 and pepL18 inserted into a thioredoxin (Trx) scaffold. Fusion to Trx increased the apparent molecular weight of the peptides, enabling the detection and characterization by SDS-PAGE and SEC. Structural prediction by AlphaFold3, caveated with the low pLDDT scores, presents a model in which the inserted pepL16 (aa20-38) epitope is solvent-exposed and structurally accessible for antibody binding (Fig. 1C). Fab_A16 was mixed with either Trx-L16 or Trx-L18, and the mixtures were subjected to SEC. Eluted fractions were collected and analyzed by SDS-PAGE (Fig. 1D). In both cases, Fab_A16 co-eluted with Trx-L16/L18 in early fractions, lane II for Trx-L16 and lane 2 for Trx-L18, which indicated the formation of stable Fab-L2 complexes. Based on the molecular weight standards, the co-eluted complex migrated around 66 kDa, consistent with a Fab-Trx-L2 complex. In contrast, excess unbound Trx-L2 proteins eluted in later fractions (lane IV for Trx-L16 and lane 4 for Trx-L18), in line with the retention observed when Trx-L16 and Trx-L18 were analyzed independently (Supplementary Figure 3). The lack of dissociation during SEC suggests that the Fab-L2 complex is stable and suitable for crystallization trials.

### Structure of Fab_A16-pepL16 Complex

Biotinylated pepL16, shown in Supplementary Table 1, was incubated in excess with Fab_A16, followed by removal of unbound peptide via SEC. The purified pepL16-Fab_A16 complex was then used in crystallization using the sitting-drop vapor diffusion method. Crystals were successfully obtained in citrate buffer (pH 5.5) containing 2 M ammonium sulfate and 200 mM NaCl, and diffraction data were collected at beamline I24 of the Diamond Light Source. The final dataset reached a resolution of 2.5 Å, with a refinement R-free value of 26%.

The isolated pepL16 is shown in Fig. 2A, extracted from the full model of the X-ray crystallographic structure of the peptide-Fab complex. In the Fab-bound complex (Fig. 2B), the peptide is resolved up to proline 34. Residues 35-38 are not visible in the electron density map, likely due to the conformational flexibility and the absence of stable interactions with Fab_A16. At the peptide-Fab_A16 interface, a coordinated ion is present at the binding site, indicated in cyan. The identity and the role of this ion will be discussed in detail below.

**Figure 2.**
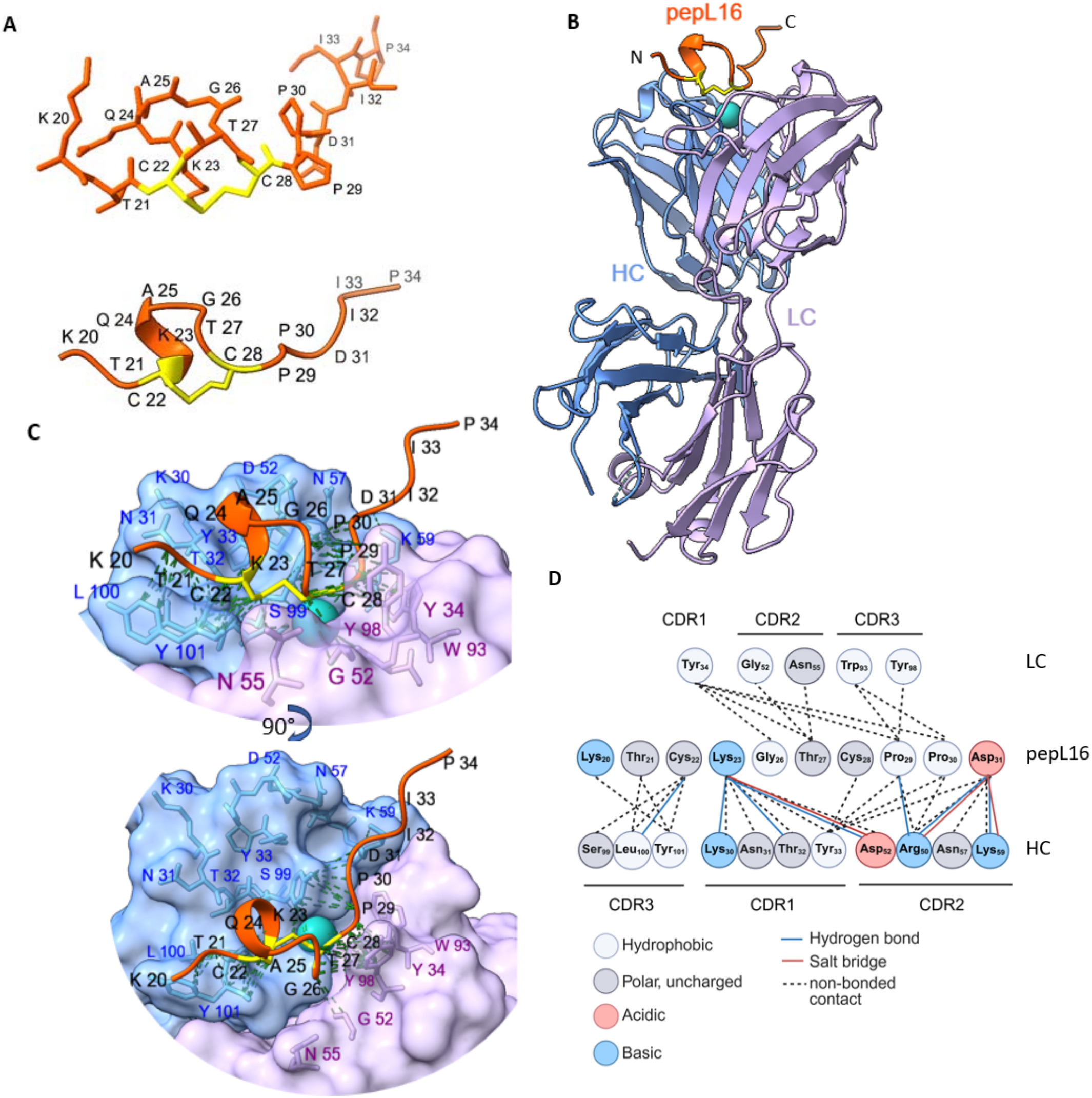
The structure of pepL16 and its binding to Fab_A16. **A.** Structure of the pepL16 extracted from the pepL16-Fab_A16 complex. The peptide conformation was determined in complex with the Fab, which is omitted here for clarity. The bond representation (top) shows individual residues within the peptide, while the ribbon representation (below) highlights the overall loop conformation, including a short -helix stabilized by the disulfide bond. The disulfide-forming cysteines (Cys22 and Cys28) are highlighted in yellow. **B.** Structure of the pepL16-Fab_A16 complex. The Fab_A16 heavy chain (HC), light chain (LC) and pepL16 are shown in ribbon representation and colored distinctly as labeled (HC blue, LC purple). The N- and C-termini of pepL16 are labeled. A bound ion is shown as a sphere in cyan within the binding interface. **C.** Interaction map between pepL16 and Fab_A16. All intermolecular contacts are shown as green dashed lines. Residues from the heavy and light chains of Fab_A16 involved in binding are labeled, and the peptide residues are labeled in black. Two orientations (90° apart) are presented to visualize the binding interface. **D.** Detailed interaction diagram between pepL16 and Fab_A16, highlighting specific hydrogen bonds and salt bridges. Residues from the heavy chain (HC) and light chain (LC) are labeled, with complementarity-determining regions (CDRs) annotated near the respective residues.

All peptide-antibody contacts are shown in Fig. 2C, with specific interacting residues detailed in Fig. 2D. The interface involves peptide residues spanning amino acids 20 to 31, while residues 32 to 34 do not participate in antibody binding. Within the interacting region, cysteine 22, lysine 23, proline 29, and aspartic acid 31 form key stabilizing interactions with Fab_A16, including hydrogen bonds and salt bridges. In addition to its direct interactions with the antibody, cysteine 22 forms a disulfide bond with cysteine 28, which stabilizes the helical conformation of the peptide (Fig. 2, yellow). Notably, the heavy chain of Fab_A16 contributes more extensively to the interaction than the light chain. All interacting residues from the antibody are located within the complementarity-determining regions (CDRs), consistent with specific and high-affinity antigen recognition.

To validate the structural conformation of the L2 epitope in the antibody-bound state, we also analyzed the structure of the extended N-terminal region of HPV16 L2 (aa1-45). However, crystallization attempts on the N-terminal region were unsuccessful, despite extensive screening. To gain preliminary insights, we turned to *in silico* modeling using AlphaFold3. The predicted structure of HPV16 L2 aa1-45 is shown in Supplementary Figure 4, with the model colored by confidence score (pLDDT). The model revealed two α-helices connected at an angle, stabilized by a disulfide bond (highlighted in yellow), with high-confidence regions (pLDDT > 90) corresponding to the helical segments. Notably, the experimentally determined peptide conformation (Fig. 2A) is consistent with the AlphaFold-predicted model of the larger N-terminal region of HPV16 L2 (aa 1-45) (Supplementary Figure 4C), featuring a single rigid α-helix stabilized by a disulfide bond (in yellow).

### PepL16 maintains structural integrity and Fab binding upon Trx fusion

Given the structural similarity between the Fab-bound pepL16 and the corresponding predicted region within the HPV16 L2 (aa 1-45), we hypothesized that the pepL16 may adopt a stable and conserved conformation in diverse contexts. We therefore sought to determine the structure of the Trx-L16–Fab_A16 complex, where Trx-L16 is an incorporation of the epitope into the thioredoxin (Trx) protein. Understanding the impact on the fold of the epitope in the Trx fusion is particularly important in the context of PANHPVAX, an L2-based vaccine candidate currently in clinical trials^26^. In PANHPVAX, tandem HPV L2 epitopes from different types are inserted into *Pyrococcus furiosus* thioredoxin (PfTrx). Attempts to crystallize the PANHPVAX antigen were unsuccessful, but a simplified version with only one epitope insertion (and in the context of *Escherichia coli* Trx^37^) proved amenable to crystallization.

The Trx-L16 fusion protein was expressed in *E. coli* and purified, followed by incubation with Fab_A16 at a molar excess of Trx-L16 to form the complex. The mixture was subjected to SEC to remove the unbound Trx-L16. Crystallization screens were performed, and crystals were obtained in citrate buffer (pH 4) containing 200 mM sodium citrate tribasic and 20% PEG 3350. To this end, X-ray diffraction data were collected to a resolution of 3.4 Å. Structural refinement using Phenix^38^ yielded a final model with an R-free of 29%. The structure of the Trx-L16-Fab_A16 complex is shown in Fig. 3A. This experimentally determined structure shows that Trx-L16 closely resembles the AlphaFold-predicted model and that the pepL16 adopts a looped conformation outward from the Trx scaffold, stabilized by flanking disulfide bonds within Trx (in yellow, with balls and stick form, Fig. 1C). As observed in the binding interface in pepL16-Fab_A16, a coordinated ion was also observed here between the peptide and antibody, marked in cyan (Fig. 3A).

**Figure 3.**
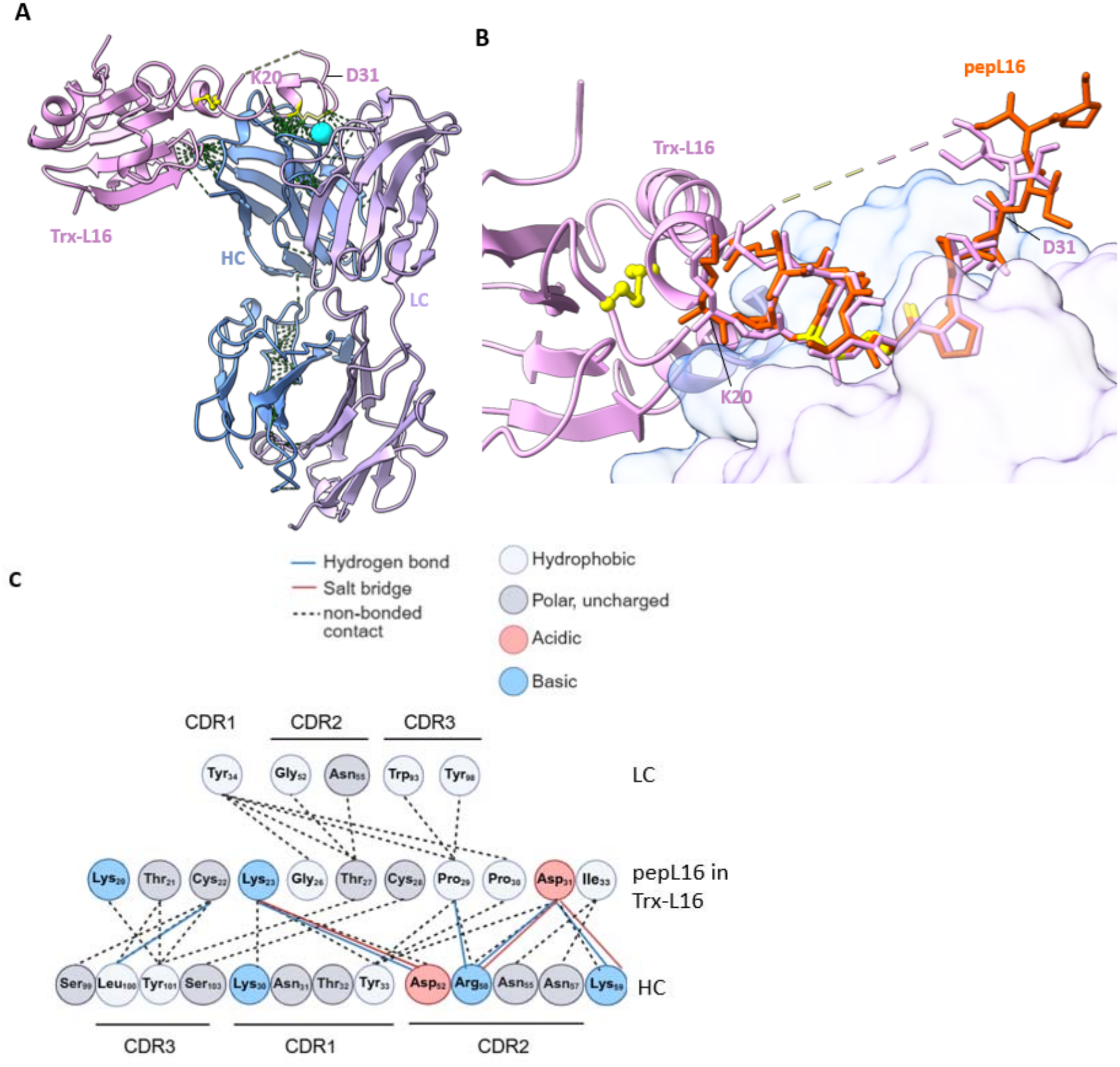
The pepL16 retains its structure when fused to Trx. **A.** Crystal structure of the Trx-L16 fusion in complex with Fab_A16. All components are shown in ribbon representation and individually color-coded. The Trx scaffold and Fab_A16 heavy (HC) and light (LC) chains are labeled. The disulfide bond within the Trx is indicated in yellow, and the cysteine residues within the pepL16 are likewise highlighted in yellow. Lys20 and Asp31 of pepL16 are labeled. A cyan sphere denotes the ion observed at the interface between pepL16 and Fab_A16. The unresolved C-terminal residues of the pepL16 are indicated by a dashed line. **B.** Structural superposition of the pepL16 in the Trx-L16 fusion (pink) and the standalone pepL16 (orange) within their respective complexes with Fab_A16. Fab_A16 is shown in surface representation. The alignment reveals high structural similarity between the fused and unfused forms of the peptide. The disulfide bond in Trx and in pepL16 are shown in yellow, and Lys20 and Asp31 are labeled. **C.** Interaction map of the pepL16 in the Trx-L16 fusion with Fab_A16 interface. Hydrogen bonds, salt bridges and non-bonded contacts are indicated. Fab_A16 heavy chain (HC) and light chain (LC) residues are labeled, with the corresponding complementarity-determining regions (CDRs) annotated beside each residue.

Structural comparison showed that the pepL16 adopts a nearly identical conformation in both the isolated pepL16-Fab_A16 complex and the Trx-L16-Fab_A16 complex (Fig. 3B), indicating that the Trx scaffold does not alter the antigenic conformation of the epitope, despite A16 having been produced against Trx-L16. The presence of the disulfide bond stabilizes the α-helical conformation of pepL16 in the Trx-fusion construct (highlighted in yellow in the ribbon representation). The only noticeable difference is that the C-terminal residue aspartic acid 31 folds back toward the Trx core, although this conformational change does not affect the epitope structure or the antibody recognition.

The Trx scaffold is oriented toward the heavy chain of the antibody (Fig. 3A). Detailed analysis of the interface, with contacts indicated by green dashed lines in Fig. 3A and expanded in Fig. 3C (pepL16-Fab_A16 interface) and Supplementary Figure 5 (Trx-Fab_A16 interface), reveals that Trx engages in interactions with the antibody, primarily through the framework regions of the heavy chain, with limited contacts involving CDR1 of the Fab heavy chain. As the A16 antibody was originally generated against the Trx-L16 fusion protein, these additional interactions are not unexpected^27^. However, the Trx contacts to CDR1 of the Fab heavy chain are characterized by a relatively small number of weaker contacts compared with the peptide-antibody interface, suggesting that Trx makes a limited contribution to the overall binding interaction and is likely less specific than the extensive contacts formed between the peptide and the antibody. This is further supported by the stable complex formed between the antibody and the isolated L2 peptide.

To evaluate whether the Trx fusion influences peptide recognition by Fab_A16, binding affinities of the isolated pepL16 and the Trx-L16 fusion were compared by surface plasmon resonance (SPR) (Supplementary Figure 6). Under the SPR assay conditions, Fab_A16 bound the isolated pepL16 with an approximately 4.3-fold higher binding affinity (K_D_ = 4.69 × 10⁻□) than the Trx-L16 fusion (K_D_ = 2.01 × 10⁻□ M). The crystal structure shows additional contact between Trx and Fab_A16, and these interactions would be expected to strengthen, rather than weaken, the intrinsic complex. The reduced affinity observed may reflect limitations of the assay rather than native binding, as the artificial Trx fusion may lead to partial occlusion or steric blockage of access to the L2 peptide in comparison to the free construct.

### A minimal epitope spanning residues 20-31 retains antibody binding and shares a conserved structure across cross-reactive HPV L2 types

Structural analysis of the pepL16-Fab_A16 complex revealed that only residues located between amino acids 20-31 of the peptide participate in binding. To test whether this shorter segment is sufficient for binding, we synthesized a truncated version of the peptide, designated pepS16 (amino acids 20-31). Given the short length of the peptide, we also synthesized a modified variant, pepMS16, with N-terminal acetylation and C-terminal amidation to minimize the net charge effects (Supplementary Table 1). Following the same protocol used for pepL16, pepMS16 and pepS16 were incubated in excess with Fab_A16 and subjected to SEC to purify the complex. Crystallization using the purified pepMS16-Fab_A16 complex in citrate buffer (pH 5.5) containing 2 M ammonium sulfate and 200 mM NaCl yielded multiple crystals. The highest-resolution dataset, obtained from pepMS16-Fab_A16 complex, diffracted to 2.2 Å and was refined to a final model with an R-free of 28% (Fig. 4A). In contrast, none of the crystals obtained from the pepS16-Fab_A16 complex contained the peptide, suggesting that the charged N- or C-termini may inhibit their co-crystallization and/or binding to the Fab.

**Figure 4.**
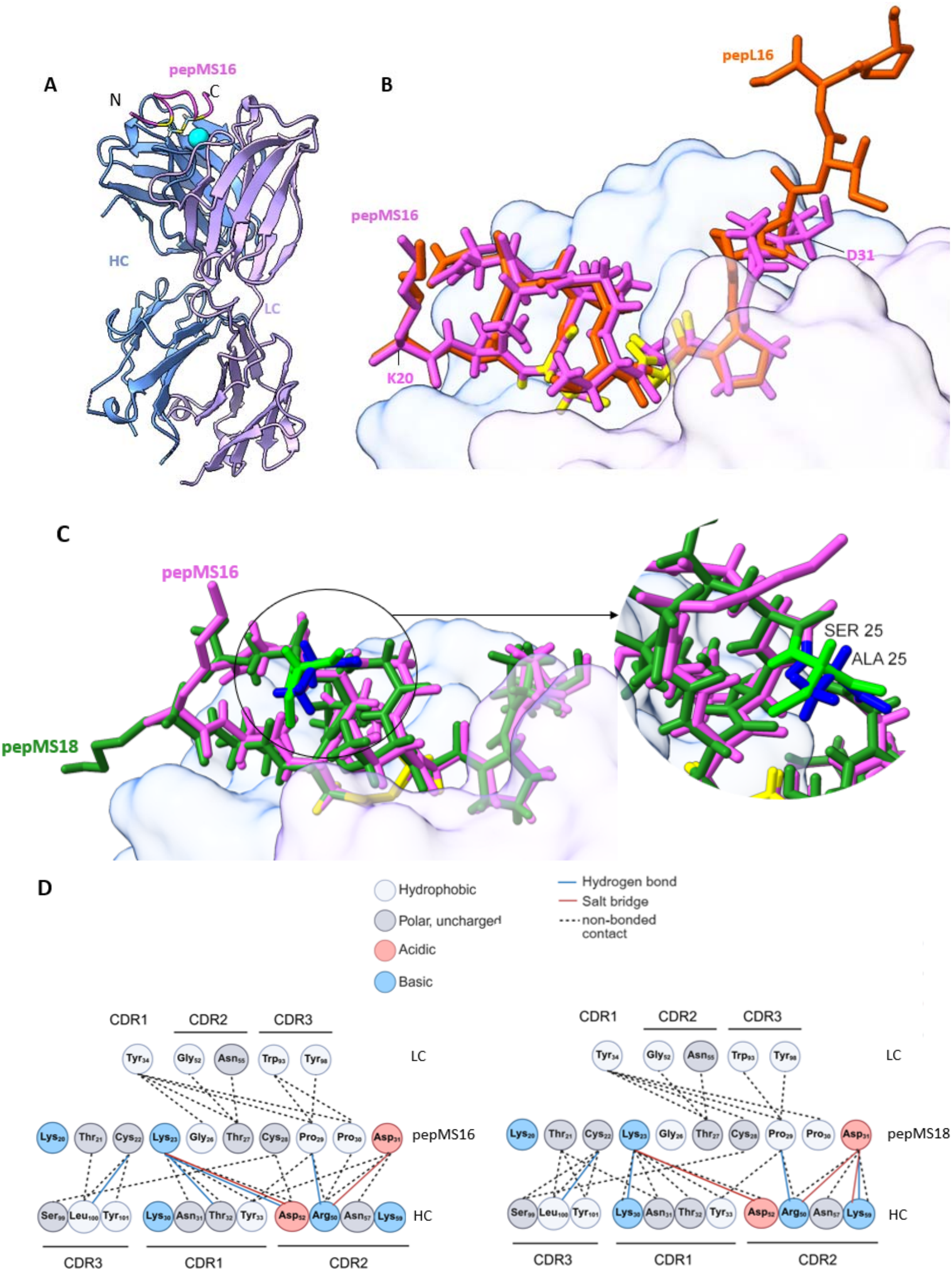
Truncated HPV 16 and 18 L2 peptides (aa20-31) are sufficient for antibody binding. **A.** Crystal structure of the pepMS16 (residues 20-31 of HPV16 L2, N-terminally acetylated and C-terminally amidated) in complex with Fab_A16. The structure is shown in ribbon representation, with each chain color-coded as indicated. The N- and C-termini of pepMS16 are labeled. The ion observed at the peptide-antibody interface is depicted as a cyan sphere. **B.** Structural alignment of pepMS16 (magenta) with the pepL16 (orange), both in complex with Fab_A16. Lys20 and Asp31 are labeled. The antibody is shown as a surface representation. The alignment demonstrates that the truncated peptide retains the conformation and the binding mode of the full-length epitope. **C.** Structural comparison of pepMS16 (magenta) and the cross-reactive pepMS18 (green) in complex with Fab_A16. Peptides are shown in stick representation, with the disulfide bond highlighted in yellow. The side chains of the divergent residue at position 25, alanine in pepMS16 (in blue) and serine in pepMS18 (lime), are circled. Fab_A16 is shown as a surface map. **D.** Detailed residue contacts between peptides and Fab_A16 were analyzed. Left panel: Residue interactions between pepMS16 and the light chain (LC) and heavy chain (HC) of Fab_A16. Right panel: Residue interactions between pepMS18 and the light chain (LC) and heavy chain (HC) of Fab_A16. The corresponding complementarity-determining regions (CDRs) are indicated adjacent to the respective residues.

As seen in the previously discussed structures of pepL16-Fab_A16 and Trx-L16-Fab_A16, the structure of pepMS16-Fab_A16 also reveals the presence of a bound ion at the interface, shown in Fig. 4A. Structural alignment with the pepL16-Fab_A16 complex shows high overlap, confirming that residues 20-31 are sufficient to recapitulate the epitope conformation and antibody interaction (shown in Fig. 4B). At the atomic level, the interactions between pepMS16 and Fab_A16 closely resemble those observed with pepL16, although the overall number of non-bonded contacts is reduced. Key residues, cysteine 22, lysine 23, proline 29, and aspartic acid 31, remain central to the interaction but form fewer hydrogen bonds and salt bridges.

Because Fab_A16 also cross-reacts with pepL18, which shares high sequence similarity with pepL16 (shown in Fig. 1A and Supplementary Table 1), we next investigated whether this cross-reactivity follows a similar binding mode. We synthesized the pepL18, as well as its truncated versions, pepS18 and pepMS18, sequences shown in Supplementary Table 1. Complexes of each with Fab_A16 were prepared and crystallized. Only the pepMS18–Fab_A16 complex yielded suitable crystals, from which a dataset was collected to 2.7 Å resolution and refined to a final model with an R-free of 28%. This also confirms that the short version of the peptide is sufficient for the binding to the antibody.

Comparison of the pepMS18–Fab_A16 and pepMS16–Fab_A16 structures (Fig. 4C) revealed highly similar binding modes. The sole sequence difference between pepMS16 and pepMS18 occurs at position 25, where serine in pepMS18 replaces alanine in pepMS16. Neither serine nor alanine participates in direct binding, and the overall epitope conformation and orientation remain conserved. A minor deviation in the position of the N-terminal lysine of the peptide was observed, but the majority of the interface is unchanged. Detailed residue-by-residue comparisons are shown in Fig. 4D, highlighting subtle variations in interactions but confirming a tightly shared binding mode.

### Chloride-binding site is conserved in Fab-peptide interactions

In the Fab_A16 -peptide complex structures, we consistently observed electron density corresponding to an ion located at the peptide-antibody interface. To identify the nature of this ion, we re-crystallized complexes of Fab_A16 with various peptides and collected diffraction data using a long-wavelength macromolecular crystallography beamline I23^39^ at Diamond Light Source synchrotron. Anomalous difference Fourier maps revealed a distinct anomalous peak of 11σ at 4.133 Å that disappeared at 4.509 Å, consistent with the expected wavelength dependence of chloride anomalous scattering across its K absorption edge and confirming the ion as chloride (Fig. 5A).

**Figure 5.**
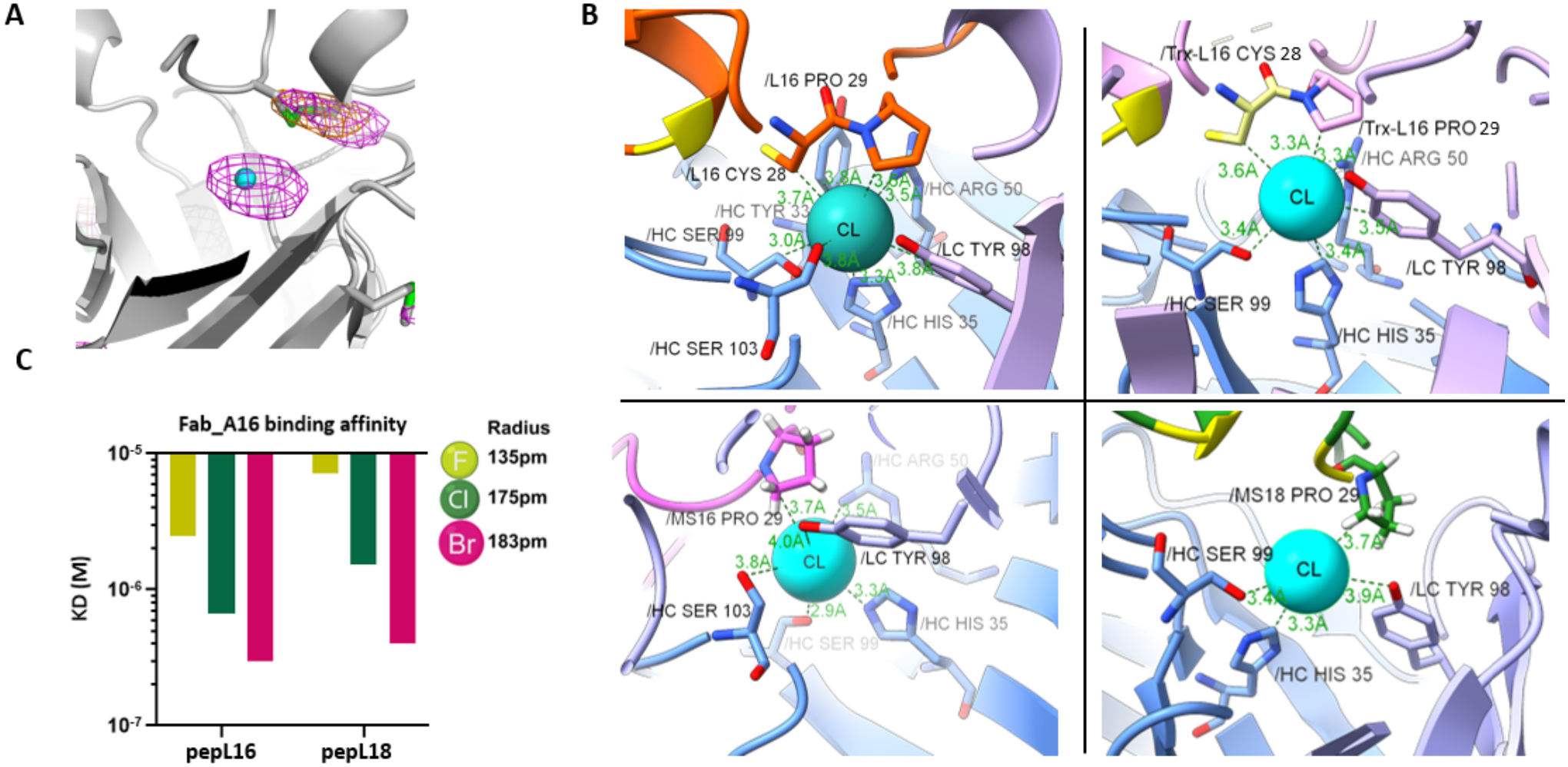
Chloride is involved in the binding between peptide and Fab_A16. **A.** Anomalous difference Fourier maps confirming the presence of the coordinated chloride ion. Maps were calculated from diffraction data collected above (4.133 Å; magenta) and below (4.509 Å; orange) the chlorine absorption edge and are displayed as mesh contoured at 4.0 sigma. **B.** Detailed interactions between the chloride ion and Fab_A16-peptide complexes. Green dashed lines denote the polar contacts, with interatomic distances labeled. Residues from both the peptide (or Trx-fused peptide) and Fab_A16 contributing to the chloride coordination are annotated. **C.** Surface plasmon resonance (SPR) analysis of Fab_A16 binding to peptides in running buffers containing different anions (NaCl, NaBr and NaF). Equilibrium dissociation constants (K_D_ value) are plotted on the y-axis. Each condition is color-coded according to the anion.

In the pepL16-Fab_A16 and Trx-L16-Fab_A16 structures, the chloride ion interacts with cysteine 28 and proline 29 of L2 (Fig. 5B, Supplementary Table 2). In the case of pepMS16 and pepMS18, only Proline 29 from the peptide is involved in chloride coordination. Notably, the interaction involving cysteine 28 appears relatively weak, with only one atomic contact (CB of cysteine 28 with chloride) at a distance of 3.6-3.7 Å. This may account for the absence of the same interface in other structures. The antibody also contributes to chloride ion coordination. In the structure of pepL16 with Fab_A16, residues from the heavy chain involved in chloride binding include tyrosine 33 (CDR1), histidine 35, arginine 50, serine 99 (CDR3) and serine 103 (CDR3). In the structure of pepMS16 with the Fab_A16 complex, histidine 35, arginine 50, serine 99 (CDR3) and serine 103 (CDR3) from the Fab heavy chain form the main contacts. The Trx-L16-Fab_A16 structure shows chloride interactions with histidine 35, arginine 50 and serine 99 (CDR3) from the Fab heavy chain. For the pepMS18-Fab_A16 complex, only histidine 35 and serine 99 (CDR3) contribute to the chloride binding. Across all structures, tyrosine 98 from the light chain CDR3 is consistently involved in chloride interaction.

Because the chloride ion bridges the antibody and L2 surfaces, we investigated whether the presence or nature of the ion influences the binding affinity between Fab_A16 and the peptides (Fig. 5C). We substituted NaCl in the running buffer for surface plasmon resonance (SPR) experiments with either NaF or NaBr, two salts that carry the same charge as chloride but differ in ionic radius, which therefore could modulate the bridging effects of an ion in this position. In the presence of NaBr, the Fab_A16 and pepL16 interaction yielded the highest affinity, with an equilibrium dissociation constant (K_D_) of 3.0E-07 compared to NaCl (K_D_ = 6.7E-07), and one order of magnitude higher than the one measured for the smallest ion with the NaF buffer (K_D_ = 2.5E-06). A similar trend was observed for the Fab_A16 interaction with L18, where the binding in NaBr buffer (K_D_ = 4.0E-07) was stronger than in NaCl buffer (K_D_ = 1.53E-06) and markedly stronger than in NaF buffer (K_D_ = 7.2E-06).

Therefore, the identity of chloride itself is likely not the essential element in binding, but instead the presence of a negatively charged ion of sufficient size. This is seen in that smaller anions like fluoride weaken the interaction (yet it still occurs) whereas larger ions like bromide strengthen the binding.

## Discussion

The structural characterization of antibody-epitope interactions through X-ray crystallography provides atomic-resolution epitope mapping and provides essential mechanistic insights to guide rational vaccine design^28,40^. The identification of critical contact residues in the immunogen permits assessment of cross-type conservation patterns for HPV and informs optimized immunogen construction. In the present study, we determined the crystal structures of a neutralizing HPV16 L2-specific antibody in complex with its cognate epitope. Our structural analysis reveals that antibody recognition is restricted to residues 20-31. This critical observation redefines the functional epitope core at approximately 12 amino acids and identifies four residues, cysteine 22, lysine 23, proline 29 and aspartic acid 31, as major binding determinants whose contact surface area substantially exceeds that of surrounding residues. Residues 32–34 are located at the periphery of the interface and do not participate in antibody binding, while residues 35-38 remain unstructured, suggesting that they are unlikely to be required for stable binding to the antibody.

Identifying a minimal binding epitope may aid the process of rational vaccine design as longer L2 peptides could reduce the effectiveness of the immune response through the inclusion of non-essential residues. The crystallographic definition of the contact surface therefore allows for a more evidence-based approach to the construction of antigenic epitopes^26,41^. A focused approach of this nature could reduce antigen complexity and the burden of vaccine synthesis, while also facilitating the production of multivalent polytope versions in which multiple minimal epitopes from different HPV types are presented. This latter strategy could potentially enhance the immune response to a complex epitope by removing competition from non-productive regions of the epitope.

It is still possible that residues outside the crystallographically defined peptide region of L2 may significantly contribute to immunogenicity in ways these limited structural examples fail to capture. For example, regions flanking the minimal version of the epitope could contribute stabilizing contacts or help anchor immune cell recognition, potentially influencing the presentation of peptides on the major histocompatibility complex. Thus, while the structural results provide a defined avenue for further vaccine development, additional studies are needed to establish that the shortened peptides in fact elicit comparable neutralizing antibody responses to the larger constructs.

Sequence analysis of representative mucosal and cutaneous HPV types showed that the two cysteine residues that define the L2 structural motif, together with aspartic acid 31, a key residue involved in antibody recognition, are among the most highly conserved positions within the epitope region (Supplementary Figure 7). Thus the most highly conserved residues in the epitope are the same ones contributing most to binding, suggesting that the immune system has focused recognition on features whose variability is limited by strong evolutionary constraints. Although the four residues make critical hydrogen bonds and salt bridges with Fab_A16 (marked with arrows in Supplementary Figure 7), other conserved residues can also contribute to the interface through numerous non-bonded contacts with Fab_A16. For example, proline 30 is highly conserved across most HPV types and forms extensive contacts with Fab_A16 despite not participating in hydrogen bonds or salt bridges. It is worth noting that HPV31 possesses a serine at this position in the sequence, a substitution previous studies have shown to markedly affect neutralization activity of another L2-specific antibody, K4^27^, suggesting that this residue may influence antibody recognition. The conservation of the residues in the minimal epitope across diverse HPV types likely explains, at least in part, the broad cross-type reactivity observed with antibodies targeting the N-terminal region of L2, supporting this region as an attractive element to utilize for potentially broadly protective HPV vaccines.

We were able to obtain two HPV-type L2 immunogenic epitope structures, HPV16 (pepL16 and pepMS16) and HPV18 (pepMS18), that have high similarity in conformation, a conformation preserved also in modeling of the peptide alone or in the context of the thioredoxin fusion. As noted, the invariance of the L2 structure and sequence suggests that, in contrast to the major capsid protein L1, the selective pressure of antigenic variation is more limited, perhaps consistent with the known weaker nature of L2-specific responses during infection. Since L2 is both relatively buried and also only transiently exposed following furin cleavage during viral entry, antigenic drift may offer low selective advantage relative to trade-offs in function, thereby preserving structural features that appear to be recognized by cross-neutralizing antibodies ^42^. These results suggest that the observed L2 peptide architecture may be intrinsic to the antigen rather than a product of antibody-induced fit. Firstly, the experimentally determined peptide structure closely resembles the corresponding region within the AlphaFold3-predicted isolated N-terminal L2 structure (without antibody), indicating that this conformation may be favored in the absence of antibody binding. Secondly, the L2 epitope structure when fused to Trx is nearly identical to that in the crystallographic model of the peptide-antibody complex. The constancy in the structure across different molecular environments is consistent with a conformational selection model of epitope binding in which the antibody recognizes a pre-existing fold rather than inducing rearrangement of the antigen^43^. In contrast, an induced fit mechanism would be characterized by significant conformational changes in the epitope before and after binding^44^. The consistency of L2 structure across unbound predicted L2 aa1-45 and the Trx-fused construct, coupled with the observation of highly similar conformations in the antibody-bound states, provides evidence that conformational selection predominates in this system, suggesting that the neutralizing epitope remains structurally stable and accessible across different contexts. We recognize, however, that as no isolated, experimentally determined structure of the free-L2 peptide exists, the evidence is indirect and suffers from uncertainty (e.g., the poor predictive performance of modeling programs with short peptides).

Although the recombinant Fab exhibited lower binding affinity than the intact antibody and lacked detectable neutralization activity in the pseudovirus-based neutralization assay (Supplementary Figure 2), these differences do not invalidate the structural interpretation of the peptide/Trx-L2-Fab complex. Antigen recognition by the Fab was confirmed by ELISA, and stable Trx-L2-Fab complexes remained intact and could be visualized throughout size-exclusion chromatography, indicating sufficient complex stability under stringent purification conditions. Most importantly, crystallization of the pepL16-Fab complex resulted in well-defined electron density for the bound peptide. The reduced affinity of the Fab relative to the intact antibody is consistent with reports demonstrating an allosteric effect from the constant domain altering binding affinity^45–48^. In addition, the Fab has a chimeric light chain, and thus the non-native lambda-variable domain/kappa-constant domain pairing could potentially alter the antibody elbow angle and heavy-light chain packing geometry, perturbing the binding to the epitope and altering affinity. In our surface plasmon resonance measurements, Fab_A16 and the intact antibody displayed comparable association kinetics (1.204 × 10□M⁻¹ s⁻¹ and 4.832 × 10□M⁻¹ s⁻¹, respectively), whereas the Fab dissociated more rapidly (kd_Fab_A16=5.834 × 10⁻² s⁻¹ versus kd_A16=1.148 × 10⁻□s⁻¹), resulting in a higher equilibrium dissociation constant. The faster dissociation is likely to reflect the absence of the Fc region and the loss of the bivalent architecture of the intact IgG and/or perturbations induced by the chimeric nature of the antibody. Altogether, these data show that the recombinant Fab construct recognizes the antigen specifically and forms a stable complex and is thus a suitable candidate for crystallographic study.

An unexpected finding in the crystal structure involves the coordination of a chloride ion at the peptide-antibody interface. The chloride ion occupies a defined position within the binding interface, making specific contacts to both L2 and antibody residues. The observation that bromide substitution maintains and even slightly enhances binding affinity (and fluoride decreases it) indicates that the interaction depends on both the geometric fit and ionic properties of the coordinated anion, rather than chemical specificity for chloride per se.

Ion-mediated stabilization of protein-protein interactions has been documented in diverse biological systems. Calcium concentration has been shown to affect protein oligomerization^49^, while zinc coordination is critical to various virus infections, such as rotavirus^50,51^. In the present case, while chloride is ubiquitous in biological systems, its specific coordination to the epitope-antibody interface raises mechanistic questions. Does this interaction occur in natural virions, or does it represent a crystallization artifact reflecting ionic conditions of the experimental environment? Is this observation limited to the specific neutralizing antibodies available? These answers carry important implications for vaccine formulation. If chloride coordination stabilizes the functional epitope in a majority of neutralizing antibody interactions, maintaining adequate chloride concentration during antigen manufacturing, storage, and immunization may emerge as a previously unrecognized critical parameter for preserving immunological potency.

Further investigation is warranted to determine whether chloride coordination is a universal feature across different HPV genotypes and their corresponding neutralizing antibodies, or unique to HPV16. Additionally, whether physiologically relevant chloride concentrations exist at epitope-antibody interfaces within the context of infection or vaccination requires direct empirical examination, potentially through kinetic studies or in vivo validation. Furthermore, whether certain chloride concentrations enhance immunogenicity is worth investigating. Addressing these questions may provide further insight into the molecular determinants of L2 epitope stability and could inform the design and formulation of future L2-based vaccine candidates.

The comprehensive structural analysis presented here contributes essential mechanistic knowledge for designing next-generation broadly protective HPV vaccines. By defining the minimal epitope core, demonstrating the epitope conformation, and identifying anion coordination as a stabilizing factor, we provide a structural foundation for rational immunogen engineering. The exceptional conservation of critical binding residues across HPV types suggests that vaccines presenting the minimal 20-31 epitope at high density and with appropriate scaffold presentation might achieve remarkably broad neutralizing antibody coverage.

Important questions remain for future work. The experimental analysis of cross-type conservation is only for HPV16 and HPV18 in this study, and these two share high sequence identity in the immunogenic epitope. Whether types with more substitutions of the identified antibody-contacting residues (such as HPV31 at Ser30) or more general sequence divergence will adopt the same conformation requires validation. Furthermore, the systematic crystallographic characterization of L2 epitopes from phylogenetically representative cutaneous and mucosal HPV types is needed to establish conservation principles across the entire genus. It will also be important to explore the kinetic and thermodynamic properties of chloride coordination under physiologically relevant conditions to assess the potential in vivo relevance. Finally, with the development of de novo antigen design tools^52,53^, optimal scaffolds presenting the minimal epitope cores could be designed that enhance immunogenicity and broaden cross-reactivity.

The structures of antibody-HPV-L2 complexes presented here outline the basis for epitope recognition by cross-neutralizing antibodies. This has revealed a potential minimal antigenic core to the immunogenic peptide of L2 used in current vaccine formulations and thereby lays the groundwork for developing new, rationally designed and potentially more broadly protective L2-based prophylactic candidates. Combined with accelerated progress in computational protein design, there is reason for optimism that future developments will produce affordable and easier to manufacture vaccine solutions to begin to mitigate the global burden of infection-associated malignancies.

## Materials and Methods

### 1. Hybridoma cell line and antibody sequencing

The mouse hybridoma cell line producing the anti-HPV16 L2 monoclonal antibody A16 was generated previously following immunization with a recombinant thioredoxin-fused HPV16 L2 peptide encompassing residues 20–38. The hybridoma cells of clone A16 (IgG1, heavy chain; *lambda* light chain) were maintained in RPMI 1640 medium supplemented with 10% fetal bovine serum (FBS) and 1% penicillin/streptomycin at 37°C in a humidified incubator with 5% CO₂. After expansion, cell pellets were generated and RNA isolated. Subsequently, the RNA from this hybridoma was sequenced to identify the variable heavy (V_H_) and light (V_L_) chains.

### 2. Recombinant Fab production

The variable regions of the A16 antibody heavy (mouse IgG1) and light (mouse *lambda*) chains were cloned into mammalian expression vectors encoding the Fab constant domains containing either mouse *kappa* light chain CL or mouse IgG2a heavy chain CH1 constant regions. The heavy chain included a C-terminal histidine tag. The heavy- and light-chain plasmids were co-transfected into FreeStyle293-F cells using 293fectin. Cell culture supernatants were harvested 6–7 days after transfection by centrifugation at 1,500 rpm for 10 min and filtered through a 0.22 μm membrane.

The clarified supernatant was concentrated and exchanged into nickel affinity binding buffer (containing 20 mM imidazole) using centrifugal concentrators. Recombinant His-tagged Fab was captured by incubating it with Ni^2+^-charged agarose resin overnight at 4°C. The next day, the resin was washed extensively with binding buffer, and the bound Fab was eluted with elution buffer containing 200 mM imidazole. Eluted protein was concentrated and exchanged into phosphate-buffered saline (PBS) to remove imidazole. Protein concentration was determined spectrophotometrically using a NanoDrop instrument, and sample purity was assessed by SDS–PAGE.

### 3. Recombinant protein expression and purification

Recombinant Trx-L16 and Trx-L18 proteins were expressed in *Escherichia coli*. Overnight starter cultures were prepared in LB high-salt medium and used to inoculate fresh medium at a 1:1000 dilution. Cultures were grown at 37°C until an OD600 of 0.6–0.8 was reached, followed by induction with 2 mM IPTG. Protein expression proceeded overnight at approximately 25°C with shaking at 100 rpm. Cells were harvested by centrifugation and lysed using a French press. Cell lysates were clarified by centrifugation (Thermo Scientific^TM^ LYNX 6000) at 14,000 rpm for 1 h. Soluble proteins were subjected to heat treatment at 65°C to remove contaminants, followed by size-exclusion chromatography using a HiLoad 16/600 Superdex 200 pg column. Fractions corresponding to the target proteins were pooled and concentrated. The final protein preps were analyzed by SDS-PAGE.

### 4. Binding complex formation and purification

Purified Fab_A16 was mixed with synthetic peptides or the Trx-L16 at a molar ratio of 1:10 (Fab:peptide) and incubated at room temperature for 30 min to allow complex formation. This mixture was then passed over a Superdex 200 Increase 10/300 GL column and the fractions containing the Fab protein (presumably with peptide bound) were pooled and concentrated for subsequent crystallization experiments.

### 5. Crystallization, data collection and structure determination

Fab_A16 was crystallized in complex with pepL16, Trx-L16, pepMS16 and pepMS18 by sitting-drop vapor diffusion at 22°C. Crystallization drops were prepared by mixing the protein complex with the reservoir solution at a 1:1 volume ratio. Crystals of the Fab_A16–pepL16 complex were obtained in an equilibration buffer consisting of citrate buffer (pH 5.5), 2 M ammonium sulfate and 200 mM NaCl. Crystals of the Fab_A16–Trx-L16 complex were grown in citrate buffer (pH 4.0) containing 200 mM trisodium citrate and 20% (w/v) PEG 3350. Fab_A16–pepMS16 crystals were obtained under conditions identical to those used for the Fab_A16–pepL16 complex, whereas Fab_A16–pepMS18 crystals were grown in citrate buffer (pH 5.5) containing 20% (w/v) PEG 6000 and 2.5% (v/v) *tert*-butanol.

For data collection, crystals of the Fab_A16–pepL16 complex were transferred to the corresponding reservoir solution supplemented with 25% (v/v) glycerol prior to flash-cooling in liquid nitrogen. Fab_A16–Trx-L16 crystals were cryoprotected in reservoir solution containing 12.5% (v/v) ethylene glycol, whereas Fab_A16–pepMS16 and Fab_A16–pepMS18 crystals were cryoprotected with 25% (v/v) ethylene glycol before flash-cooling. X-ray diffraction data were collected at the Diamond Light Source. Diffraction data were processed by Xia2-dials, Xia2-3dii, autoPROC, Xia2.multiplex or STARANISO, and the structures were solved by molecular replacement followed by iterative cycles of model building in Coot and refinement in PHENIX. Data collection and refinement statistics are summarized in Supplementary Table 3.

### 6. Anomalous diffraction data collection and analysis

Long-wavelength anomalous diffraction data were collected from the same Fab_A16–peptide crystal on beamline I23 at Diamond Light Source (Didcot, UK) at wavelengths of 4.133 and 4.509 Å, above and below the Cl K absorption edge, respectively. Data were collected using the interleaved method with alternating 90° wedges until complete 360° datasets had been recorded at each wavelength. Data were processed with xia2/DIALS^54^, and anomalous difference Fourier maps were calculated with ANODE with the default sigma threshold of 4σ^55^, following the workflow previously described for element identification by anomalous scattering^39^. The anomalous datasets are summarized in Supplementary Table 4.

### 7. Enzyme-linked immunosorbent assay (ELISA)

Polyvinyl 96-well plates were coated with streptavidin overnight at 4°C and blocked with 1.5% (w/v) milk in PBS. N-terminally biotinylated HPV16 or HPV18 L2 peptides (aa20-38) were immobilized on the coated plates for 1 h at room temperature. Following washing with 0.3% PBST (1X PBS with 0.3% Tween-20), serial dilutions of Fab_A16 prepared in blocking buffer were added and incubated for 1 h at 37°C. After washing, HRP-conjugated anti-κ chain or anti-His secondary antibody diluted 1:3000 in blocking buffer was added and incubated for 1 h at 37°C. Plates were washed and developed with ABTS, 2,2’-azino-bis(3-ethylbenzothiazoline-6-sulfonic acid), substrate in the presence of hydrogen peroxide. Absorbance was measured 5–10 min after substrate addition at 405 nm. Background values from negative control wells were subtracted from all measurements.

### 8. Surface plasmon resonance

Binding kinetics were measured using a Biacore T200 instrument. Anti-His antibody (Cytiva) was immobilized on an HC30M biosensor chip (Xantec) and used to capture His-tagged Fab_A16. Measurements were taken in a buffer of 10 mM HEPES/NaOH (pH 7.4), 150 mM NaCl and 0.005% Tween-20. In the ion substitution experiments, sodium chloride was replaced with sodium bromide or sodium fluoride at identical concentrations. Analytes pepL16, pepL18 and Trx-L16 were then injected into the system with immobilized Fab. In a second experimental setup, biotinylated pepL16 (amino acids 20–38) was instead bound to a Sensor Chip SA (Cytiva) via streptavidin–biotin capture, and either Fab_A16 or the intact A16 Ig antibody was injected separately as analyte in a buffer of 10 mM HEPES/NaOH (pH 7.4), 150 mM NaCl, 0.005% Tween-20, and 50 µM EDTA. The association and dissociation phases were monitored in real time and the kinetic rate constants calculated with Biacore software from which equilibrium dissociation constants (K_D_) were determined.

### 9. Pseudovirus-based neutralization assay on HPV16

The neutralizing activity of Fab_A16 and the intact A16 antibody against HPV16 was evaluated using a pseudovirus-based neutralization assay. HPV16 pseudovirus carrying a Gaussia luciferase reporter gene was diluted to achieve a luminescence signal of approximately 1 × 10 counts upon substrate addition. Fab_A16 (0.2 mg/mL) was initially diluted 1:20 and subjected to serial threefold dilutions to a final dilution of 1:4,860. Similarly, the intact A16 antibody (1 mg/mL) was initially diluted 1:500 and serially diluted threefold to a final dilution of 1:121,500. Different antibody dilutions were incubated with HPV16 pseudovirus at room temperature for 30 minutes to allow binding of the antibody to the pseudovirus. HeLa TK4 cells were then added to the mixture and the cultures incubated at 37 °C in a humidified atmosphere containing 5% CO₂ for 48 h, after which 10 µL of culture supernatant was collected from each well and mixed with Gaussia luciferase substrate. Reporter activity was then quantified by luminescence measurements to assess pseudovirus infection and antibody-mediated neutralization.

### 10. AlphaFold prediction and structural analysis

The amino acid sequence of the HPV16 L2 N-terminal region was submitted to AlphaFold 3 for structure prediction. Five independent prediction runs were performed, and the resulting models were structurally aligned for comparison. Predicted structures were analyzed using CCP4mg. Structural visualization and figure preparation were performed using UCSF Chimera, CCP4mg and PyMOL. Experimental crystal structures were refined in PHENIX and manually rebuilt in Coot.

## Acknowledgements

The authors would like to thank Diamond Light Source for beamtime (proposal mx36331), and the staff of beamlines I23 and I24 for assistance with crystal testing and data collection.

We thank the Next-Generation Sequencing core facility at the German Cancer Research Centre (DKFZ) in Heidelberg for their support. We also thank Michele Biase for his valuable assistance with the sequence data analysis of the A16 monoclonal antibody.

Yueru Zhang’s position was funded by the Wilhelm-Sander-Stiftung. The funder had no role in study design, data collection and analysis, decision to publish, or preparation of the manuscript.

## Author Contributions

Y.Z., M.M. and E.S. contributed substantially to the conception and design of the work. Y.Z. performed most experiments, analyzed the data, managed the project, and wrote the initial draft of the manuscript. J.P.Z. collected the X-ray diffraction data, contributed to the structural analysis and the structure refinement. M.v.S. supported the recombinant Fab production and performed part of the protein crystallization. P.S. performed the surface plasmon resonance experiments and reviewed the corresponding section of the manuscript. T.S. and I.H. analyzed the sequencing data and identified the variable regions of the heavy and light chain of the antibody. K.E.O. provided beamline support during X-ray diffraction data collection at Diamond Light Source beamline I23. E.K. assisted with protein analysis by SDS–PAGE. C.C. contributed expertise in antibody biology and interpretation of the results. M.M. and E.S. contributed to data interpretation, supervised the project, revised the manuscript, and provided the resources required for the project. E.S. provided scientific guidance on structural work throughout the project. All authors reviewed, edited, and approved the final manuscript.

