## Supplementary information for "Characterization of a Minimal Structural Determinant in the Major Cross-Neutralizing Epitope of the Human Papillomavirus L2 Capsid Protein"

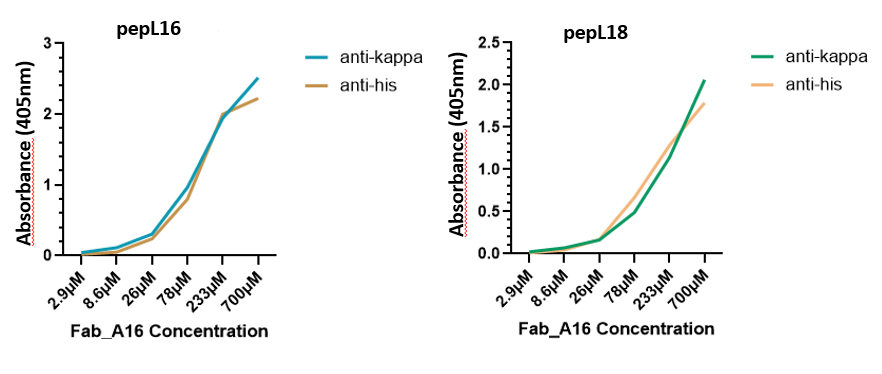
**Supplementary Figure 1. Recombinant Fab_A16 retains binding to HPV16 and HPV18 L2 peptides.** Enzyme-linked immunosorbent assay (ELISA) measuring the binding of recombinant Fab_A16 to L16 and L18 peptides at varying concentrations (x-axis). Two secondary antibodies were employed for detection: anti-kappa light chain and anti-his tag, as indicated with different colors in the graph. Data demonstrates consistent binding affinity of the recombinant Fab to both peptides, confirming the preservation of antigen recognition.

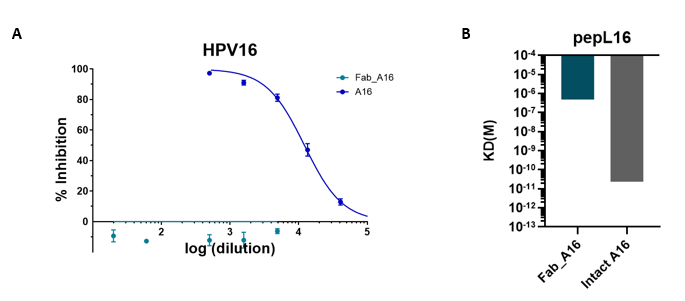
**Supplementary Figure 2. Comparison of the neutralizing activity and binding affinity of Fab_A16 and the intact A16 antibody.** A. Neutralization of HPV16 pseudovirus by Fab_A16 and intact A16, assessed using a pseudovirus-based neutralization assay. Luminescence signals at each antibody dilution were normalized to those obtained in the pseudovirus-only control and used to calculate the percentage of inhibition. Intact A16 exhibited neutralizing activity, achieving greater than 95% inhibition at lower dilutions, with neutralization progressively decreasing as the antibody concentration declined. In contrast, Fab_A16 failed to achieve inhibition, even at the highest tested concentration. B. Surface plasmon resonance (SPR) analysis of Fab_A16 and intact A16 binding to pepL16. The equilibrium dissociation constants (KD) were 4.847 × 10⁻⁷ M for Fab_A16 and 2.375 × 10⁻¹¹ M for intact A16, representing an approximately 20,400-fold difference in binding affinity.

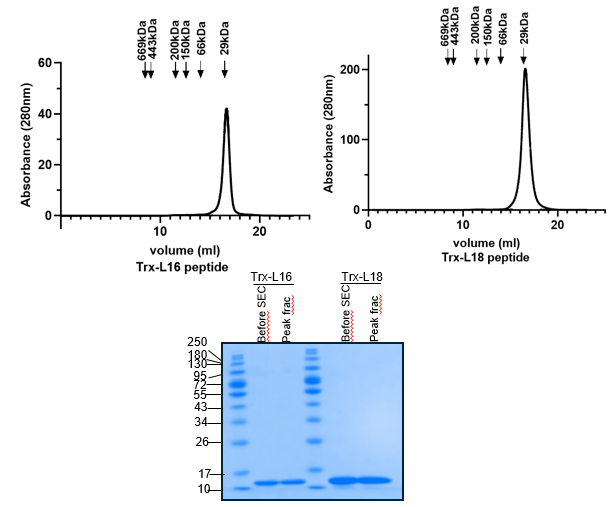
**Supplementary Figure 3. Size-exclusion chromatography (SEC) analysis of Trx-L16 and Trx-L18 in the absence of Fab_A16.** Trx-L16 and Trx-L18 were analyzed individually by SEC without Fab_A16 and eluted at later retention volumes compared with their respective runs in the presence of Fab_A16. Trx-L16 eluted at a position corresponding to a molecular weight below 29 kDa based on the standard calibration, matching peak *f* observed in the Trx-L16/Fab_A16 complex run. Trx-L18 eluted at a position corresponding to peak *b* in the Trx-L18/Fab_A16 complex run. Samples collected before SEC and from the indicated peak fractions were analyzed by SDS-PAGE, confirming consistency with the apparent molecular weights observed by SEC.

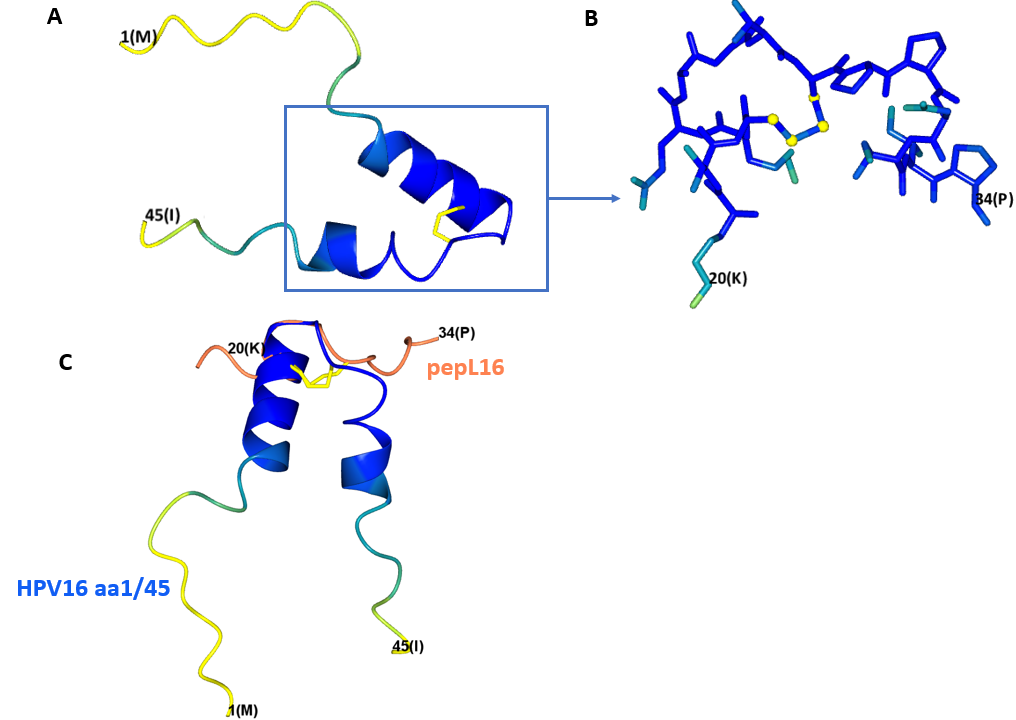
**Supplementary Figure 4. AlphaFold3-predicted structure of HPV16 L2 N-terminal region (aa1-45).** A. Predicted 3D model of HPV16 L2 amino acids 1-45 was generated by AlphaFold3, color-coded by predicted Local Distance Difference Test (plDDT) scores: blue indicates high confidence (plDDT ˃ 90), green indicates moderate confidence (plDDT 70-90), and yellow represents lower confidence (plDDT 50-70). B. Detailed view of the two α-helices within the predicted structure, shown in stick representation with terminal residue names annotated. The disulfide bond stabilizing the helices is highlighted in yellow balls. C. Structural superposition of the experimentally determined pepL16 structure and the AlphaFold3-predicted structure of HPV16 L2 residues 1–45. The structures were aligned in CCP4MG and are shown in ribbon representation.

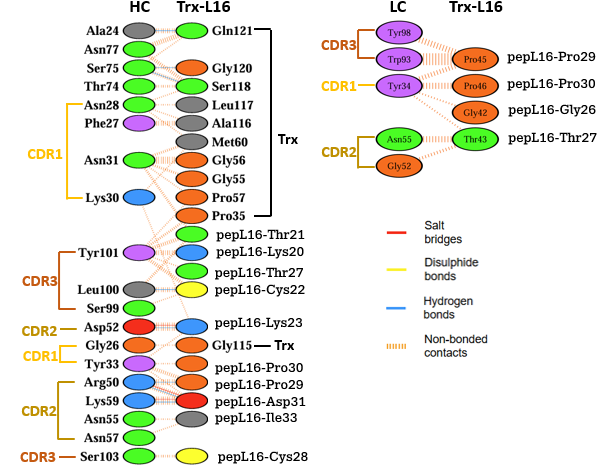
**Supplementary Figure 5. Detailed residue interactions between Trx-L16 and Fab_A16.** Residue-level contacts between the Trx-L16 fusion protein and Fab_A16 are shown, with complementarity-determining regions (CDRs) of the heavy chain (HC) and light chain (LC) labeled in distinct colors.

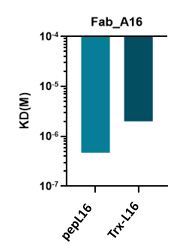
**Supplementary Figure 6. Trx fusion does not increase the binding affinity of pepL16 to Fab_A16.** Surface plasmon resonance (SPR) analysis comparing the binding affinities of the pepL16 alone and the Trx-L16 fusion protein to Fab_A16. Equilibrium dissociation constants (K_D_ value) are plotted on the y-axis, with sample types indicated on the x-axis.

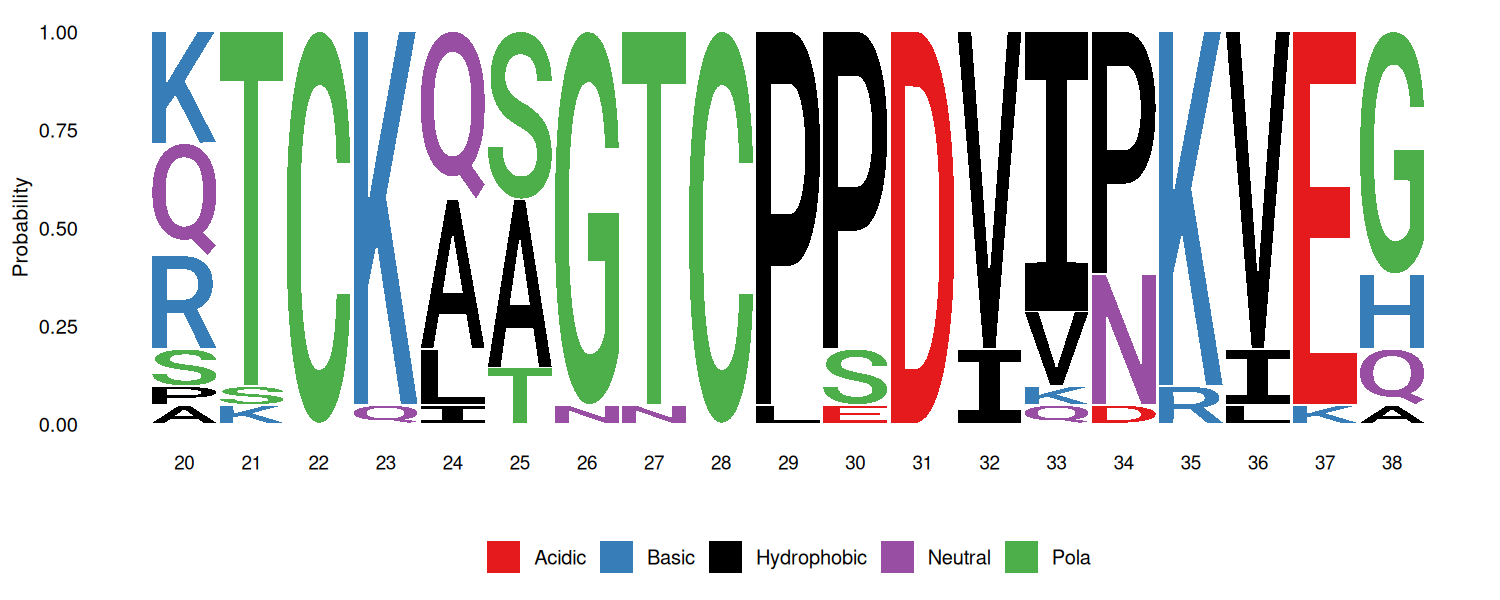

**Supplementary Figure 7. Sequence alignment of the L2 epitope (residues 20–38) from representative mucosal and cutaneous HPV types.** The alignment includes HPV1, HPV2, HPV4, HPV6, HPV11, HPV16, HPV18, HPV27, HPV31, HPV33, HPV35, HPV39, HPV45, HPV51, HPV52, HPV56, HPV58, HPV59, HPV68, HPV73, and HPV82. Among the aligned sequences, Cys22, Cys28, and Asp31 are the most highly conserved residues. Additional residues, including Thr21, Lys23, Gly26, Thr27, Pro29, Lys35, and Glu37, also show a high degree of conservation across HPV types. Several of these conserved residues participate in direct interactions with the A16 antibody, suggesting that preservation of key contact residues may contribute to the broad recognition of L2 epitopes among diverse HPV types. Residues identified as key contributors to the antibody-binding interface are indicated by arrows. R studio package ‘ggseqlogo‘ is used for generating this plot.

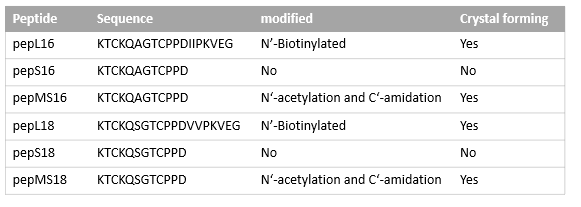

Supplementary Table1. Information on the peptides

Supplementary Table 2. Residues involved in the chloride-coordinated interface

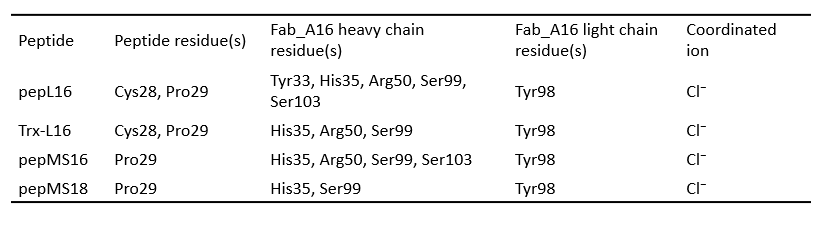

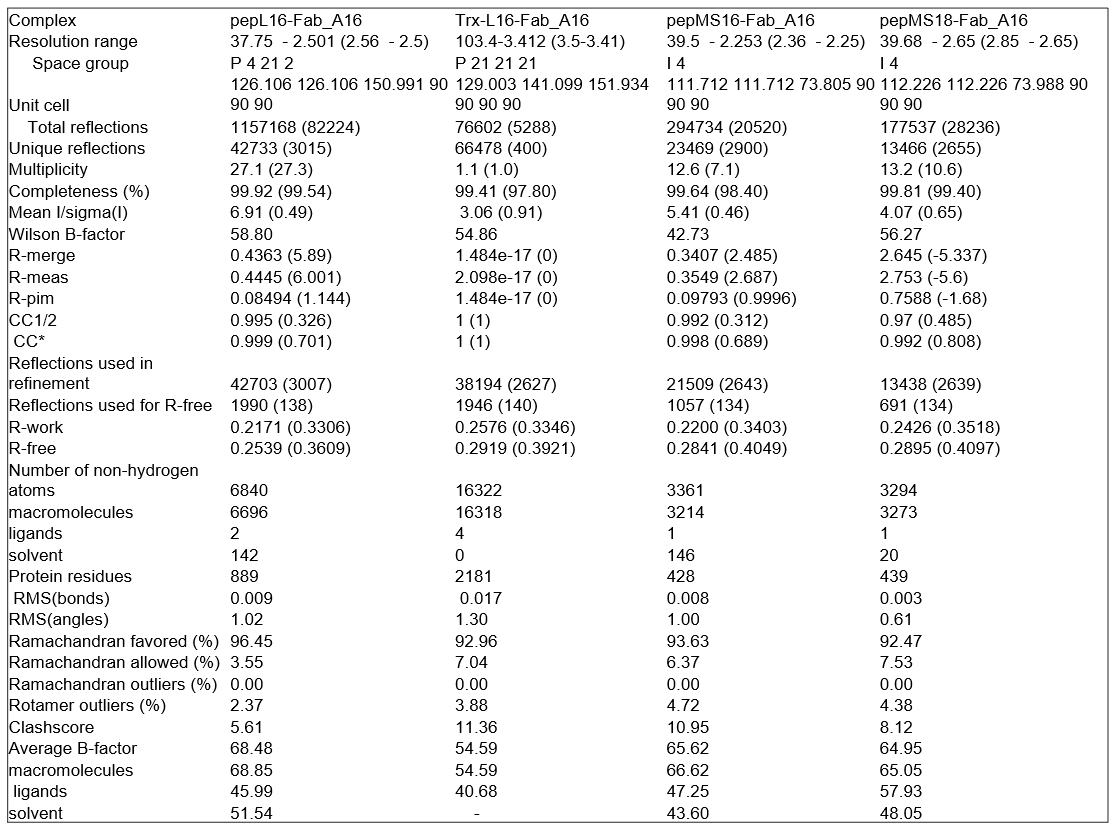
Supplementary table 3. Crystallographic Statistics

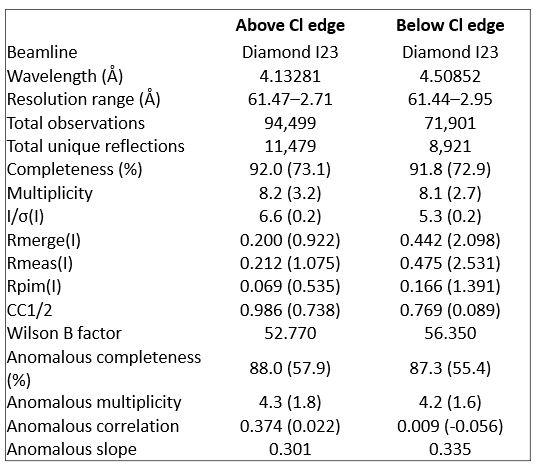
Supplementary table 4. Anomalous datasets
